# From tube to Taxon: Rapid, non-invasive eDNA sampling from individual arthropods by short term storage in tubes

**DOI:** 10.64898/2026.12.23.776501

**Authors:** Arndt Schmidt, Judith Paetsch, Franziska Witt, Marie Götz, Thomas Udelhoven, Christian Ulrich Baden, Christian Maus, Carolin Vollmer, Henrik Krehenwinkel

## Abstract

Molecular biology has revolutionized our ability to study arthropod biodiversity. But while molecular analysis of arthropod specimens usually relies on invasive sampling, there are scenarios, where it is desirable to keep specimens alive and intact after DNA analysis. This includes work with endangered taxa, or the genotyping of specimens upfront of bioassays. Here, we explore the possibility to non-invasively collect environmental DNA (eDNA) from arthropods by simply placing them in tubes for brief time periods. We test various factors for their effect on eDNA yield, including the addition of a paper cut out as foothold for the animals, different DNA isolation protocols, primer choice, the specimen’s duration in the tube, its taxonomy, ontogenetic stage and sex. Aside from mitochondrial barcoding, we test the possibility to recover nuclear DNA. We show that arthropod eDNA can be routinely enriched and amplified after simply placing individual specimens in Eppendorf tubes for 15 minutes and precipitating their DNA. Afterwards, the specimen can be released or used for bioassays. The approach works highly reliable across all nine tested arthropod taxa from six orders, their ontogenetic stages and sexes. Our protocol is of great importance for future DNA barcoding, population genetic and phylogenetic analysis of arthropods, especially in cases when the specimen’s intactness and survival is of the essence. Non-invasive sampling of arthropod eDNA will greatly contribute to our ability to study endangered species, assist environmental legislation, to foster community science projects, and to identify or genotype specimens prior to experiments, for example in pest management.

## Introduction

Molecular biology has revolutionized our ability to characterize and identify arthropod biodiversity from gene to ecosystem. Population genomics enables researchers to study evolutionary adaptation and identify local strains or genetic resistances (Stapley et al. 2010; Nielsen et al. 2009). Phylogenomics has contributed to an unprecedented resolution of the tree of life. And DNA barcoding and metabarcoding have developed into irreplaceable tools for the rapid characterization and discovery of biodiversity (Antil et al. 2023; Compson et al. 2020).

For a molecular analysis, genetic material from the organism of interest has to be acquired (Hebert et al. 2003; Jinbo et al. 2011). To isolate DNA from an arthropod specimen, different approaches can be used. Commonly, the entire specimen is homogenized to maximize the DNA yield. This is, for example, widespread in metabarcoding analysis (Nielsen et al. 2019; Buchner et al. 2021; Elbrecht et al. 2017). Often, however, the morphological integrity of the specimen needs to be retained, for example, when it is supposed to be studied taxonomically. In such cases, a small section of the specimen can be removed, for example a leg, without damaging its overall morphology (Monroe et al. 2010; Starks & Peters 2002). Non-destructive DNA isolation (Castalanelli et al. 2010) or direct PCR are two even less invasive approaches, to preserve a specimen’s morphology. All these approaches usually rely on dead specimens as DNA source. However, in some cases, DNA of living specimens is required without impairing the sampled specimen.

<u>1) Bioassays with arthropods:</u> When designing bioassays to explore behavioral, physiological, or pesticide resistance phenotypes, the specimen’s genotype may be critical to know before the experiment is performed. This requires DNA sampling. To not alter the experimental response of the specimen, this DNA sampling needs to avoid stress factors (e.g. removal of body parts) as much as possible (Milinski 1997).
<u>2) Rare species with conservation value:</u> For rare and protected species, methods like leg- or wing clipping have been prosed as non-lethal alternatives, which can even be performed in the field and do not require the collection of the animal (Monroe et al. 2010; Hamm et al. 2010). However, even minor changes to the body structure can have negative effects on survival and fitness of the affected individuals (Starks & Peters 2002).
<u>3) Community science:</u> The requirement to sacrifice specimens can also constrain the participation of community scientists in biodiversity monitoring. Killing specimens in order to identify and ultimately protect them does not resonate well with laypeople. Invasive sampling by community scientists may also inadvertently lead to the killing of rare or protected taxa. This limits community science work on insect diversity to species easily identifiable in the field, for example butterflies.
<u>4) Wildlife trade:</u> Global wildlife trade is a major threat to the persistence of many species. This also includes several arthropod taxa, who are highly sought by collectors of and fetch high prices in the pet trade (Marshall et al. 2022). Customs often confiscate shipments of living exotic arthropods. To estimate their conservation status and the severity of the offense, these specimens have to be quickly and gently identified.

Considering this background, a tool to extract arthropod DNA non-invasively is needed. A promising solution is environmental DNA (eDNA) analysis. Every organism releases traces of their DNA when interacting with its environment. Miniscule eDNA traces from a bite marks, shed skins or faeces on a plant surface suffice to safely detect the presence of an arthropod (Mahla et al. 2025; Schmidt et al. 2025; Thomsen & Sigsgaard 2019), eDNA usually comprises community level data, e.g. a mix of DNA from multiple insects, which have interacted with a plant (Mahla et al. 2025; Schmidt et al. 2025; Thomsen & Sigsgaard 2019; Stothut et al. 2024). But eDNA analysis can also target individual species. This can be achieved by using species specific molecular assays, which only amplify the taxon of interest (Schneider et al. 2016; Valentin et al. 2020; Kirtane et al. 2022). Another option is targeted eDNA collection, for example directly from a leaf mine (Pirtle et al. 2021; Mlynarek et al. 2017). This, however, will only work for taxa, who leave clearly detectable and distinct traces in their environment. Alternatively, exuviae or frass from insect specimens kept in captivity can be used as a DNA source (Ali et al. 2019; Bubnič et al. 2020). However, this requires a long handling time, which is often impractical.

Consequently, a rapid and robust method for non-invasive eDNA sampling of individual arthropod specimens is needed. The required assay should be fast, simple and minimize the handling time of the targeted specimen. The assay should also be taxonomically versatile, e.g. the same approach should work equally well across the highly diverse arthropod phylum. Last, it should be directly applicable in the field, avoiding the need to bring the specimen out of its environment. Such an assay would promise important advances for taxonomic identification and the study of genetic variation in endangered arthropods, the advancement of community science, to ease the execution of bioassays and to assist authorities in the enforcement of conservation legislation.

Even miniscule traces of an organism suffice to leave a detectable eDNA trace in their environment, for example individual hairs of a bee. Hence, a very brief interaction of an arthropod with a surface should suffice to collect its eDNA (Schmidt et al. 2025; Stothut et al. 2024). We here test the possibility of simply leaving an arthropod specimen in an Eppendorf tube for a brief time period and then extracting its eDNA after releasing the specimen. The arthropod will walk around in the tube, loose hairs and scales or defecate, possibly leaving enough eDNA to identify it by DNA barcoding and to analyse its genetic variation.

To test this approach, we performed several experiments. **1)** We tested if adding a small paper strip into the tubes increases the eDNA yield. A paper strip provides structure and foothold, hence will make it easier for the specimen to walk around in the tube, possibly leading to more deposited eDNA. **2)** We then tested two different DNA extraction methods, differing by their simplicity. We compared the DNA yield after a) directly precipitating out the eDNA by simply adding isopropanol to the tube and b) performing a complete DNA extraction including a cell lysis step. A simple alcohol wash would be cheaper and easier than a full-scale DNA isolation. **3)** We then explored the necessary time the animals need to spend in the tube to deposit sufficient eDNA for a reliable analysis. To make our approach practicable in field settings and minimize impacts on the arthropod, this time should ideally be only a few minutes. To explore the taxonomic and ontogenetic versatility of our approach, we **4)** tested its utility with various different arthropod species, from different order, as well as their larvae and adults. We **5)** also explored differences of eDNA deposition between different sexes of insects. And last, we **6)** explored the recovery efficiency of nuclear eDNA by targeting a single copy microsatellite locus. The detection of nuclear DNA would open up our approach to phylogenetic and population genetic studies, as well as specific traits of individuals (e.g. pesticide resistances) beyond simple species identification. This makes our approach valuable for applications in fundamental as well as applied science.

## Material and Methods

### Experiment 1 & 2: Influence of adding of paper strips, DNA isolation method, and primer choice on eDNA yield

For the first two experiments, we placed individuals of the same size of the house cricket *Acheta domesticus* for 24 hours individually into sterile 2 ml tubes. We prepared 40 tubes each with one individual. Into half of the tubes, we also added a small paper strip to test if this increases eDNA recovery. After 24 hours we removed the crickets.

For eDNA isolation we tested two different extraction methods, each with and without paper strips in the tubes. Extractions were performed in a room dedicated for this task. For the first extraction we simply added 300 µl of isopropanol (Roth, Karlsruhe, Germany) and 0.5 µl of Glycoblue (Invitrogen/Thermo Fisher Scientific, Carlsbad, USA) as co-precipitant into the tubes. Afterwards we inverted the tubes 50 times and spun them down at a speed of 14,000 rpm for 3 minutes. Then we poured off the liquid and washed the remaining DNA pellet with 70 % ethanol. After letting the pellet airdry, we eluted it with 10 ul DNA hydration solution (Qiagen, Hilden, Germany).

For the second extraction method we followed the Qiagen Puregene (Qiagen, Hilden, Germany) protocol but used homemade lysis buffer (10mM Tris pH 8, 100mM NaCl, 10 mM EDTA pH 8, 0.5% SDS). The lysis was done for 60 minutes. In short, first the cells are lysed using the homemade lysis buffer and proteins are broken down by proteinase k. After protein removal the DNA is precipitated using isopropanol and Glycoblue. The DNA was also eluted in 10 µl.

For all experiments, we measured the concentration of extracted DNA using a Qbit fluorometer (Thermo Fisher, Scientific Inc., Waltham, USA). For the PCR amplification we tested two different primer pairs. The first one was a combination of fNoPlantF_270 (RGCHTTYCCHCGWATAAAYAAYATAAG) and mlCOIintR_W (GRGGRTAWACWGTTCAWCCWGTNCC) (noPlant), which amplifies a 116 bp long fragment (Krehenwinkel et al. 2022). The second primer pair was ZBJ-ArtF1c (AGATATTGGAACWTTATATTTTATTTTTGG) and ZBJ-ArtR2c (WACTAATCAATTWCCAAATCCTCC) (ZBJ), which amplifies a 255 bp fragment (Zeale et al. 2011). Both primer combinations target the CO1 gene and amplify a broad range of arthropod taxa. The Qiagen Multiplex PCR kit (Qiagen, Hilden, Germany) was used for amplification and the PCR was prepared under a dedicated workstation (VWR, Radnor, USA) with 10 µl reaction volumes, consisting of 1 µl of each 0.5 µM primer, 5 µl of multiplex master mix, 2 µl of sterile water and 1 µl of DNA extract. PCRs were performed in T100 Thermal Cyclers (Bio-Rad, Hercules, USA) with an annealing temperature of 46 °C and 35 cycles for both primers. The success of the PCR was checked with 1.5 % agarose gels and afterwards Illumina TruSeq Adapters (Illumina, California, USA) were attached to the 5’end using a dual index PCR (see Lange et al. 2014) with five cycles and an annealing temperature of 55 °C. Again, the success was checked using gel images. Samples from each indexed PCR were pooled in equal amounts. We did not adjust the samples by quantity, as we intended to use read number per sample as indicator of eDNA recovery. The final pool was cleaned from leftover primers using magnetic beads (1:1 sample to beads ratio, see Jolivet & W. Foley 2015). Negative controls for every step in the molecular workflow (DNA isolation & PCR) were sequenced along the samples to check for contamination. An Illumina Miseq with a Miseq Reagent kit (Illumina Inc, San Diego, California, USA) was used to sequence the final library.

### Experiment 3: Testing for the necessary time for eDNA deposition

For the third experiment we placed individuals of *Acheta domesticus* into 2 ml tubes. This time, they were removed after different time periods following a geometric time series: 3.45 minutes, 7.5 minutes, 15 minutes, 30 minutes, 1 hour, 2 hours, 4 hours, 8 hours and 16 hours. For every time period we prepared 8 samples and the tubes were frozen directly after the removal of the cricket. The molecular workflow was done as described above for experiments 1 & 2. As the Puregene based DNA extraction worked better than simple alcohol precipitation in the previous experiment, this protocol was also used for DNA extraction here. We also omitted paper strips from the tubes, as these also did not improve detectability in experiment 1 & 2. The primer pair fNoPlantF_270 and mlCOIintR_W (noPlant) was used for amplification.

### Experiment 4: Testing the utility of our approach across different arthropod lineages and ontogenetic stages

For the fourth experiment we tested the efficiency of our approach across diverse arthropod species, orders and ontogenetic stages. We used seven different species from two classes, four orders, seven families and two different ontogenetic stages. The species were *Dichelops melacanthus* (Hemiptera, Pentatomidae - adult & larvae), *Phaedon cochleariae* (Coleoptera, Chrysomelidade - adult & larvae), *Chilo suppressalis* (Lepidoptera, Crambideae - adult & larvae), *Plutella xylostella* (Lepidoptera, Plutellidae - adult), *Nilaparvata lugens* (Hemiptera, Delphacidae - adult), *Myzus persicae* (Hemiptera, Aphididae - adult) and *Tetranychus urticae* (Trombidiformes, Tetranychidae - adult). For every species and life stage we prepared eight tubes and the arthropods were removed after 15 minutes. One individual of each species and life stage and tube was used for most species. An exception was made for the very small species *Nilaparvata lugens* (2 individuals), *Myzus persicae* (∼50) and *Tetranychus urticae* (∼15). The molecular workflow was performed as described in experiment 1 & 2.

### Experiment 5: Testing differences in eDNA deposition across different sexes

To test for differences in eDNA deposition between sexes, we used male and female specimens of the leafcutter bee species *Megachile rotunda.* Each eight adult males and females were each left in 2 ml Eppendorf tubes for 15 minutes and then released. DNA was extracted from the tubes, the DNA then amplified and libraries prepared as described above. As MiSeq sequencing became unavailable in Germany due to a copyright lawsuit of Illumina, we used Novaseq sequencing for these samples.

### Experiment 6: Recovery of nuclear DNA

To test whether it is possible to obtain nuclear DNA from the time series of *Acheta domesticus* we tested previously published microsatellite primers (Gupta et al. 2020). We ordered four of the published primer pairs and tested them for their amplification success from DNA extracts prepared from tissue samples of the house cricket. The most consistently working primer pair was Adome-Tri-6 (F: ACCCCATGAACCCAATTCTGA; R: AATTGCGGCAAGTGGAACTG). This primer pair was hence chosen for our experiment. A PCR was prepared as explained above with an annealing temperature of 56 °C. Amplification success was then checked on a 1.5 % agarose gel. As the used primers were species specific, we did not sequence to PCR product but simply scored amplification success based on gel images.

### Data processing and statistical analysis

For analysing the demultiplexed fastq files containing the raw reads the Apscale pipeline v4.1.4 (Buchner et al. 2022), based on VSEARCH (Rognes et al. 2016) and cutadapt (Martin 2011), was used with default settings. The length cutoff after primer trimming was 153 – 161 bp for the ZBJ and 60 – 68 bp for the noPlant primer combination. The Midori2 gb261 (Leray et al. 2022) reference database with the local BLASTn function, based on blast+ (Camacho et al. 2009) was used to taxonomically assign the exact sequence variants (hereafter ESV). The thresholds for taxonomic assignment were as follows: ≥ 98 %: species level, ≥ 95 %: genus level, ≥ 90 %: family level, ≥ 85 %: order level. To account for index carryover, all reads below four were set to zero. The negative controls were summed up separately for each experiment and subtracted from the corresponding ESVs for each sample. Furthermore, ESVs not belonging to the phylum Arthropoda were removed.

Statistical analyses were conducted in R version 4.2.2 (R Core Team 2024) using RStudio version 2024.12.1 (RStudio Team 2020). Negative-binomial models were fitted using the MASS package (Ripley & Venables 2009), cluster-robust covariance matrices were calculated using the sandwich package (Zeileis et al. 2020), and estimated marginal means and contrasts were obtained using emmeans (Lenth & Piaskowski 2017). Data processing and figure making were performed using tidyverse (Wickham et al. 2019), vegan (Oksanen 2010) and ggplot2 (Wickham 2016).

Target-read counts were analysed using negative-binomial regression with a log link because their variance substantially exceeded the mean; observed zeros were retained as valid count outcomes. For the extraction experiment, treatment, primer, and their interaction were included in the model. Under the design assumption that the two primer observations originated from the same biological extract, an HC1 cluster-robust sandwich covariance matrix was calculated with extract as the clustering variable using sandwich::vcovCL() (Zeileis et al. 2020). Exposure time and taxon-stage group were analysed as categorical predictors. Adult species were compared separately, and adult-larvae differences were evaluated as three planned within-species contrasts. Estimated marginal means were back-transformed to the response scale, and contrasts were reported as ratios of expected read counts with pointwise 95 % confidence intervals. Raw p-values were adjusted within each predefined family using Holm’s method. Qubit concentrations contained many measurements recorded as zero and were analysed with Kruskal-Wallis tests followed by Holm-adjusted Wilcoxon comparisons. Comparisons between identical all-zero groups were assigned p = 1 and retained in the Holm family. Detection proportions were reported with exact binomial 95 % confidence intervals.

## Results

### Experiment 1 & 2: Influence of adding paper strips, DNA isolation method, and primer choice on eDNA yield

In total 1,357,594 raw reads were obtained after sequencing for the noPlant primer and after filtering 988,398 reads were retained from which 653,189 belonged to *Acheta domesticus*. For the ZBJ primer 1,106,627 raw reads were obtained and filtering reduced them to 530,111 reads from which 304,821 belonged to the target species. *Acheta domesticus* were detected in nearly all samples across all experimental designs.

We explored the use of two extraction methods (Fig. 2, Table 1). For both extraction methods we also tested if a small paper strip in the tube increased the DNA yield. Furthermore, we tested two different primer pairs. *Acheta domesticus* was found in almost all 80 samples, except in two with paper and three without paper in the isopropanol ZBJ preparation. Recovered target-read counts differed among the extraction–primer combinations (LR = 22.23, df = 7, p = 0.0023). Within ZBJ, Puregene without paper produced more expected reads than both Isopropanol treatments and Puregene with paper. Puregene with paper also produced more expected reads than Isopropanol without paper. Within noPlant, Puregene without paper produced more expected reads than Isopropanol without paper. There was no evidence that adding paper strip improved read recovery. For Puregene with the ZBJ primer, adding paper was instead associated with a significant reduction in expected read counts. The noPlant Primer produced significantly more expected reads than ZBJ under all four extraction conditions. Relative to ZBJ, fitted mean read counts for noPlant were 4.78-fold higher with Isopropanol without paper, 4.01-fold higher with Isopropanol and paper, 1.38-fold higher with Puregene without paper, and 2.43-fold higher with Puregene and paper. All four comparisons remained significant after Holm correction, although the difference under Puregene without paper was marginal (p_holm_ = 0.047).

**Figure 1:**
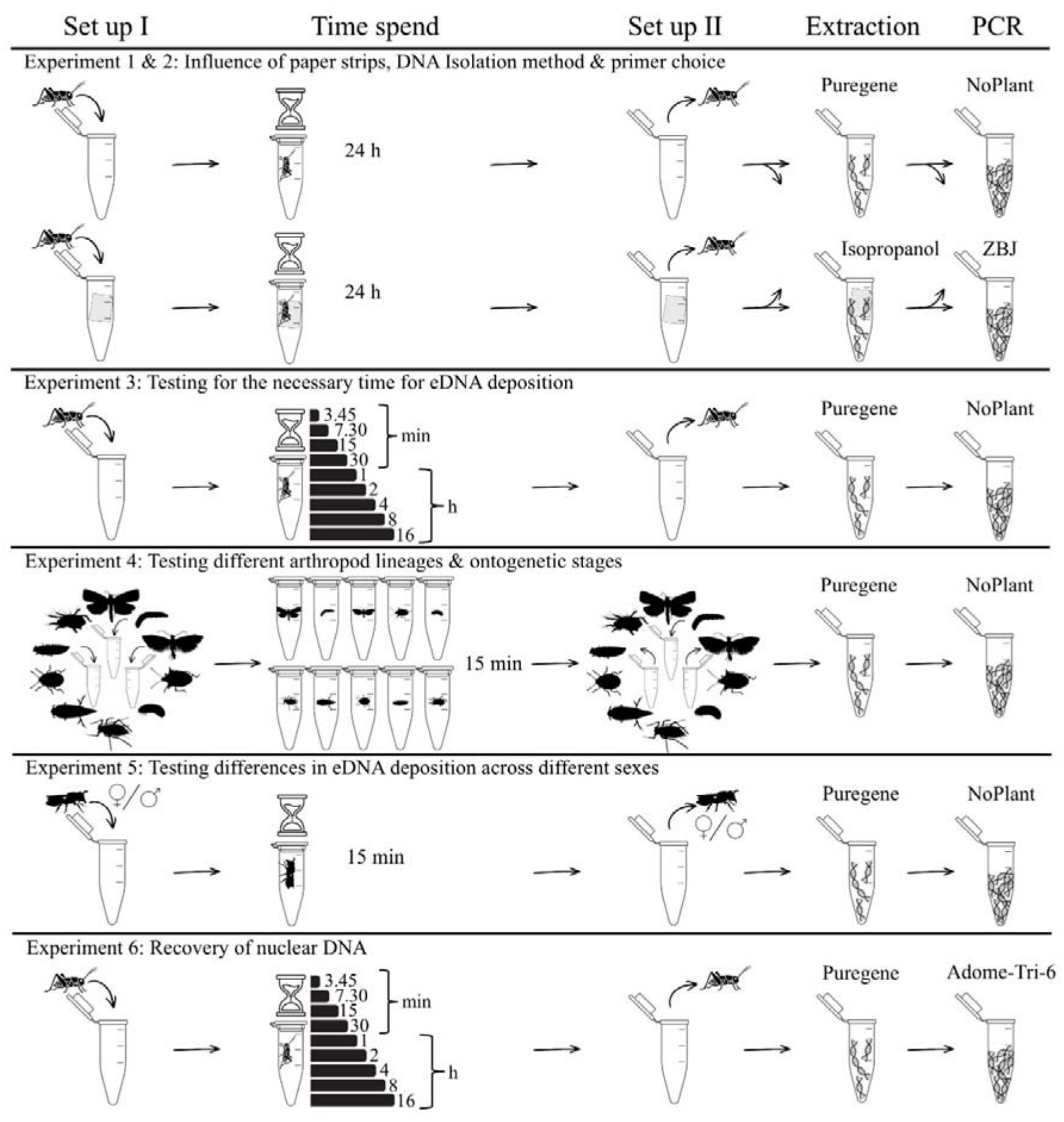
Experimental design, divided into five experiments and the laboratory steps. The experiments build on one another, and each experiment incorporates the results of the previous one. First, the influence of paper strips, the DNA isolation method and the PCR primers was tested (Experiment 1 & 2). Next, the required incubation time (Experiment 3), different arthropod species and life stages (Experiment 4) and different sexes (Experiment 5) were investigated, and finally, the feasibility of nuclear DNA amplification was examined (Experiment 6). Experiment 1, 2, 3 and 5 used Acheta domesticus, Experiment 5 used Megachile rotunda, while Experiment 4 used seven different species of arthropods and two life stages. The preparation for the experiment involves placing the arthropods in tubes (Set up I), waiting for a specified period of time (Time spend), and then releasing them (Set up II). This is followed by the DNA extraction (Extraction) and PCR amplification steps. Made with Canva.

**Figure 2:**
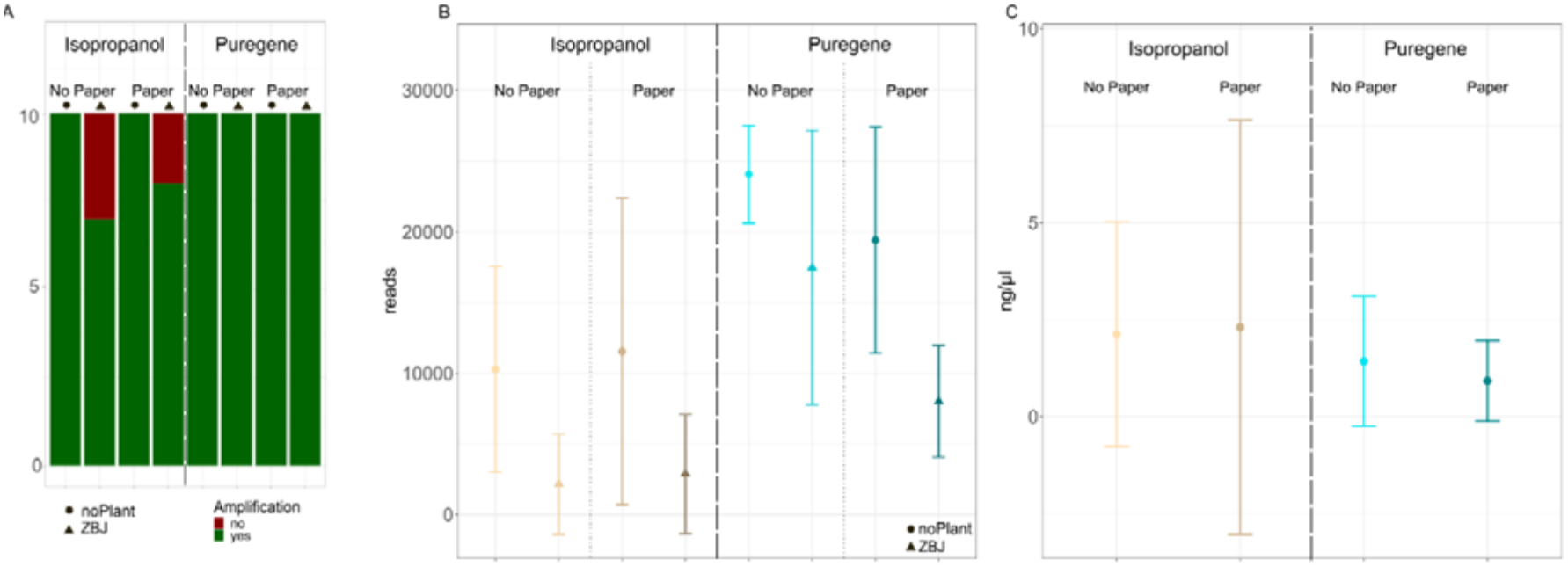
Experiment 1 & 2. Recovery of Acheta domesticus eDNA using different extraction methods, which were a simple alcohol precipitation (Isopropanol) and an isolation including a lysis (Puregene), and two different primers (noPlant & ZBJ). Further, we tested if adding paper increases DNA recovery. (A) Proportion of samples in which Acheta domesticus was detected. (B) Read abundance of Acheta domesticus for each method. (C) eDNA concentration of the samples isolated with the different extraction methods and with and without paper.

**Table 1:** Read abundances of Acheta domesticus for each method for Experiment 1 & 2. Recovery of Acheta domesticus DNA using different extraction methods, which were a simple alcohol precipitation (Isopropanol) and an isolation including a lysis (Puregene) and two different primers (noPlant & ZBJ).

| **Extraction** | **noPlant** (reads) | **ZBJ** (reads) |
|---|---|---|
| Isopropanol | 10,271 ± 7,259 | 2,148 ± 3,536 |
| Isop + Paper | 11,548 ± 10,863 | 2,874 ± 4,20 |
| Puregene | 24,074 ± 3,465 | 17,459 ± 9,704 |
| Pure + Paper | 19,425 ± 7,997 | 8,001 ± 3,947 |

We also tested for differences in the recovered DNA concentration between treatments. Qubit concentrations did not differ signficantly among the four extraction–paper protocols.

### Experiment 3: Testing the necessary time for eDNA deposition

1,442,032 raw reads were obtained from the third experiment. After sequencing and filtering 1,161,247 reads were retained of which 741,426 belonged to *Acheta domesticus*. We tested the influence of the time the crickets stayed in the tubes on eDNA read number (Fig. 3). Exposure time clearly affected target-read recovery. The shortest time period (3.45 min) had the lowest read number (1,341 ± 2,987 reads) and *Acheta domesticus* was only detected in four out of eight samples for this treatment. The read count was also significant lower than the six later exposure groups after multiplicity correction (for 7.30 min, 15 min, 30 min, 1 h, 4 h: p_Holm_ <0.05). All eight samples were positive at every exposure from 7:30 minutes onward, ranging between 13,353 ± 5,677 (4 h) and 7,705 ± 5,736 (2 h) reads, and no differences among these later groups remained significant.

**Figure 3:**
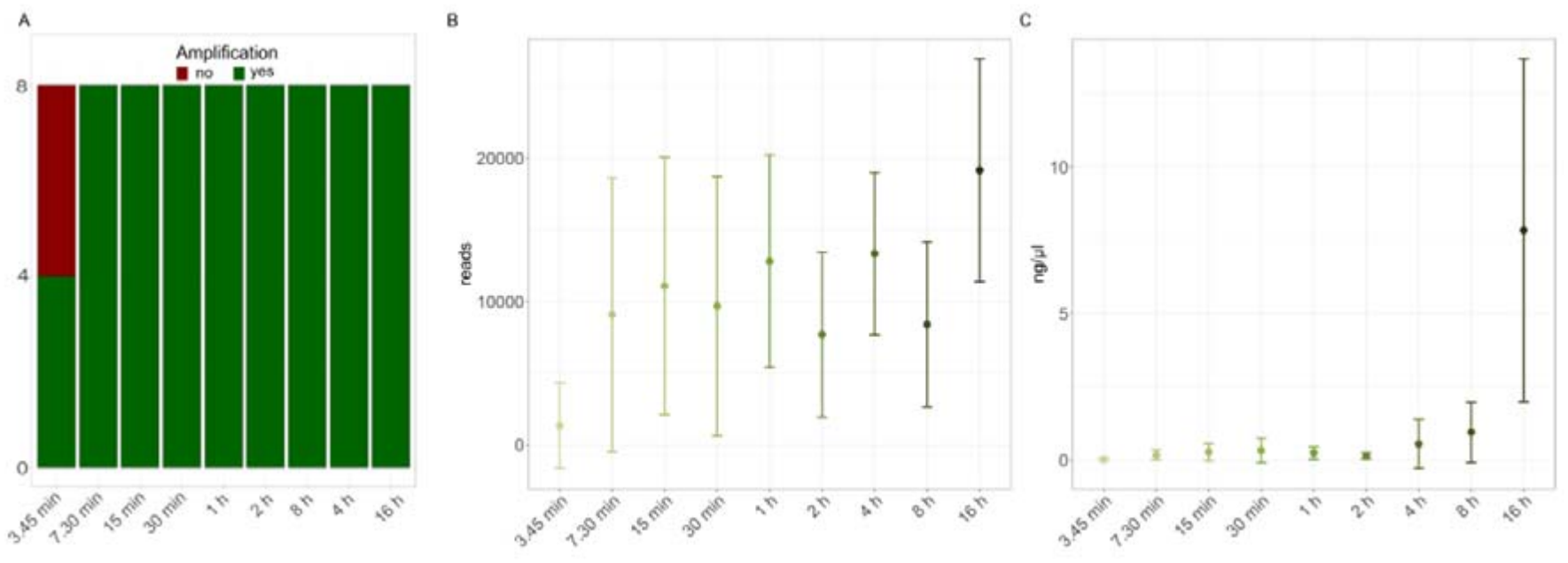
Experiment 3. Recovery of Acheta domesticus DNA for different timespans the individuals spend in the tubes. (A) Count of samples in which DNA of Acheta domesticus was recovered. (B) Read count recovered of Acheta domesticus in the different samples. (C) DNA concentration measured for each sample of the different timespans.

Qubit DNA concentrations differed significantly among exposure times (Kruskal–Wallis test H = 35.91, df = 8, p <0.001). After Holm correction across the 36 pairwise Wilcoxon tests, concentrations after 16 hours (median: 5.780 ng/µL) were significantly higher than after 3.45 minutes, 7.30 minutes, 15 minutes, 30 minutes, 1 hour, 2 hours, and 4 hours (Holm-adjusted, p = 0.0246 – 0.0404). The difference between 16 hours and 8 hours (median: 0.610 ng/µL) did not reach statistical significance after correction. Concentrations after 4 hours and 8 hours were also significantly higher than after 3.45 minutes (p_holm_ = 0.0374 and 0.0411, respectively). No other pairwise differences remained significant after Holm correction.

### Experiment 4: Testing the utility of our approach across different arthropod lineages and ontogenetic stages

1,698,475 raw reads were obtained of which 1,441,347 reads were retained after filtering. Of those filtered reads, 1,124,582 belonged to the seven target species (*Dichelops melacanthus*, *Phaedon cochleariae*, *Chilo suppressalis*, *Plutella xylostella*, *Nilaparvata lugens*, *Myzus persicae* and *Tetranychus urticae*). Every tested species was recovered using our workflow after being placed in the tubes for 15 minutes. For most treatments and species all eight out of eight replicates detected the target species (Fig. 4). Only in two of eight samples of *Chilo suppressalis* larvae, in six samples of *Dichelops melacanthus* and in three samples of *Nilaparvata lugens* the target species was not identified.

**Figure 4:**
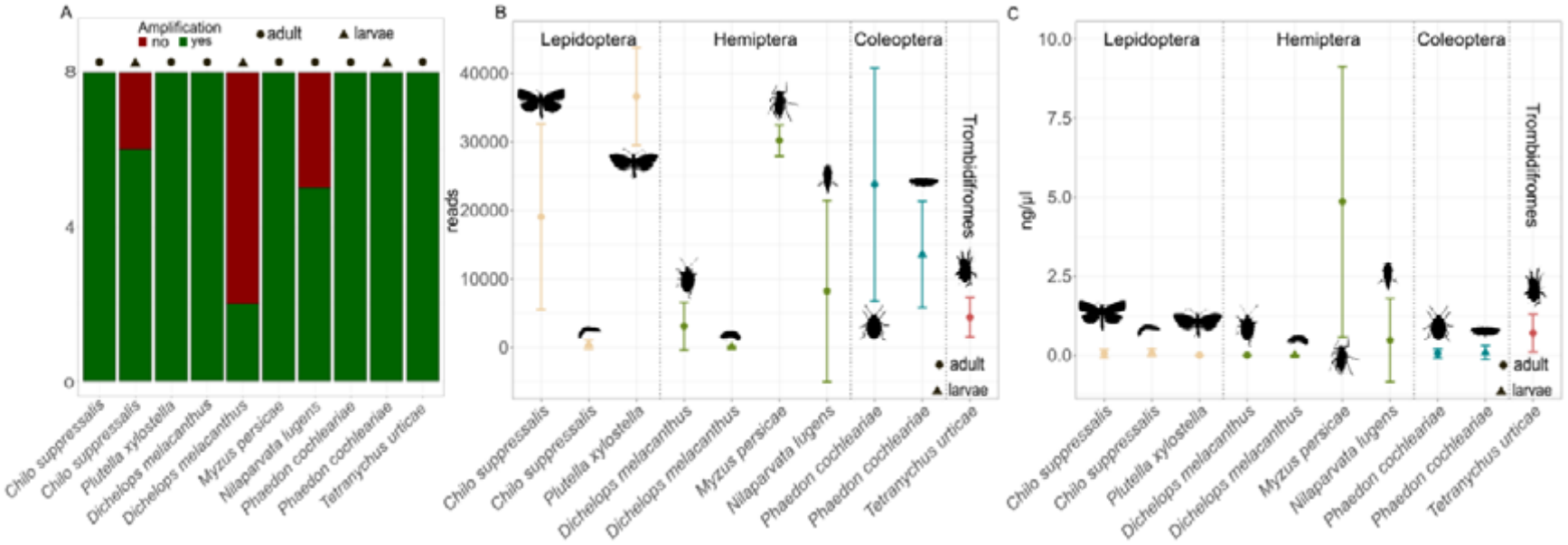
Experiment 4. Recovery of different arthropod species and ontogenetic stages, which were placed for 15 minutes in tubes. (A) Count of samples in which the DNA of the target species was detected. (B) Read count recovered of the different targeted arthropod species. (C). DNA concentration measured for each species and ontogenetic stage.

Target-read counts differed significantly among the ten taxon–stage groups (LR = 59.69), df = 9, p <0.001) and among the seven adult species considered separately (LR = 23.79, df = 6, p <0.001). After Holm correction, adult *Plutella xylostella* (36,601 ± 7,145), *Myzus persicae* (30,180 ± 2,278), *Phaedon cochleariae* (23,754 ± 16,997), and *Chilo suppressalis* (19,036 ± 13,556) produced significantly more expected target reads than adult *Dichelops melacanthus* (3,079 ± 3,501 reads), with fitted mean ratios ranging from 6.18 to 11.89. *Plutella xylostella* and *Myzus persicae* also produced more expected reads than *Tetranychus urticae*, by factors of 8.32 and 6.86, respectively. No other adult-species contrasts remained significant after Holm correction.

Within-species comparisons of the effect of ontogenetic stage showed substantially higher expected read counts for adults than larvae in *Dichelops melacanthus* (76.5-fold; adult: 3,079 ± 3,501 reads; larvae: 40 ± 80) and *Chilo suppressalis* (46.8-fold; adult: 19,036 ± 13,556; larvae: 407 ± 652; both p_Holm_ <0.001), whereas no adult–larvae difference was detected for *Phaedon cochleariae* (adult 23,754 ± 16,997; larvae: 13,530 ± 7755; p_Holm_ = 0.418).

We also measured the recovered DNA concentration from each treatment. *Myzus persicae* (4.85 ± 4.28 ng/µl) and *Tetranychus urticae* (0.70 ± 0.59 ng/µl) had a significantly higher concentration than the other species (pairwise Wilcoxon test, p <0.05). The other arthropods showed values from zero detected DNA (*Dichelops melacanthus* and *Plutella xylostella*) to 0.50 ± 0.14 ng/µl (*Phaedon cochleariae*). No significant distinction between adult and larvae was found (*Chilo suppressalis*: adult 0.05 ± 0.13 ng/µl, larvae 0.08 ± 0.11 ng/µl, *Dichelops melacanthus*: adult 0.00 ± 0.00 ng/µl, larvae 0.00 ± 0.00, *Phaedon cochleariae*: adult 0.05 ± 0.14 ng/µl, larvae 0.0 8 ± 0.22 ng/µl).

### Experiment 5: Testing differences in eDNA deposition across different sexes

We next explored differences in eDNA shedding rates between different sexes. Except for one male specimen, all of the analysed 16 *Megachile* specimens could be successfully sequenced, irrespective of their sex (Fig. 5A). There was no significant difference in the recovered read count between male (9,070 ± 11,451) and female (8,527 ± 5,343) specimens (Kruskal–Wallis test, p >0.05). However, the read count distribution showed a slightly higher variation in males (0 – 28,694 reads) than females (1,277 – 15,446 reads). We also found no significant difference between the recovered DNA concentration from male (0.42 ± 0.48) and female (0.28 ± 0.51) specimens (pairwise Wilcoxon test, p_holm_ >0.05).

**Figure 5:**
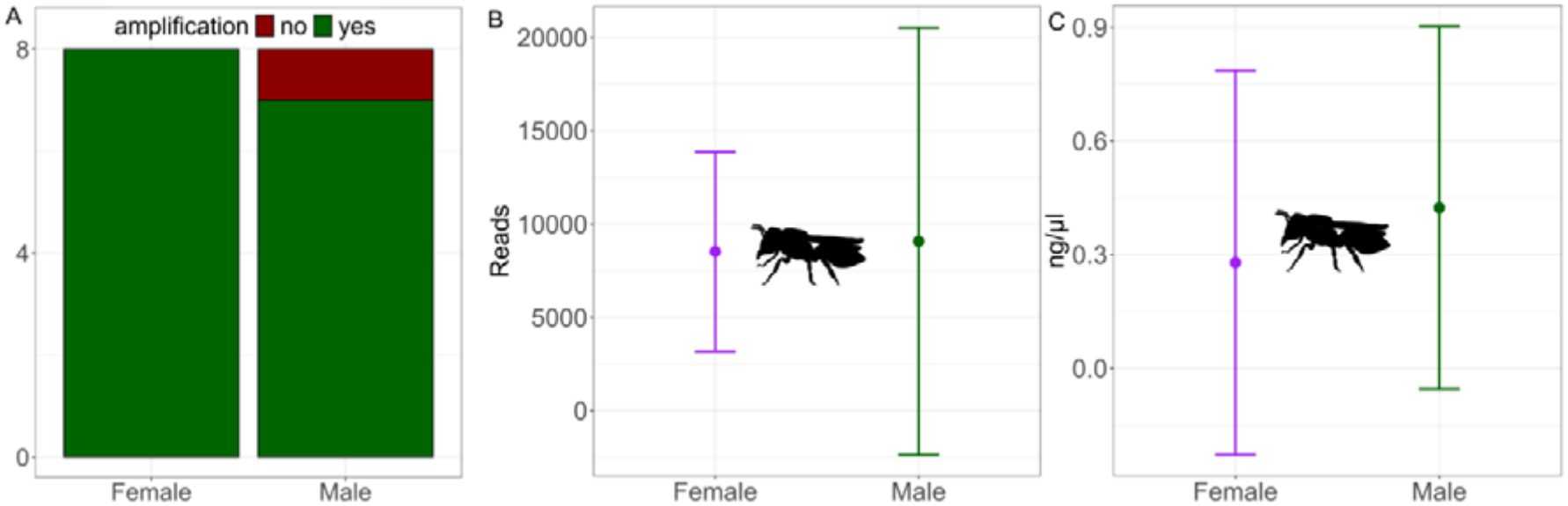
Experiment 5. Recovery of different sex of Megachile rotundata, which were placed for 15 minutes in tubes. (A) Count of samples in which the DNA of the target species was detected. (B) Read count recovered of the sex. (C). DNA concentration measured for each sex.

**Figure 6:**
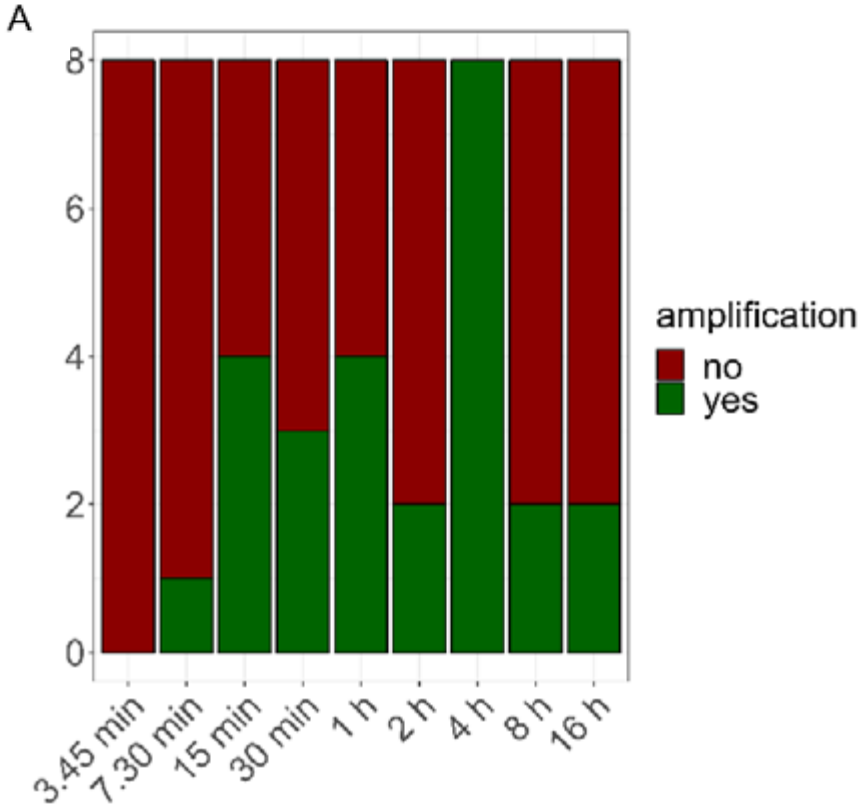
Experiment 6. Recovery of nuclear DNA for different timespans the individuals spend in the tubes. Count of samples in which nuclear DNA of Acheta domesticus was recovered.

### Experiment 6: Recovery of nuclear DNA

We then tested whether nuclear DNA can be amplified from our samples. In comparison to the mitochondrial markers, the number of sucessfully amplifying samples for the nucelar marker was signficantly lower (Fishers Exact Test; p <0.001). After 3.45 minutes there were no clear bands visible, for the 7.30 minutes samples only one sample amplified (1/8). The samples of 15 minutes and 1 hour showed amplification in fifty percent of the samples (4/8), while only one sample amplified after 30 minutes and two after 2, 8 and 16 hours. Only for the 4 hour exposure all 8 samples showed successful amplification.

## Discussion

### A non-invasive protocol for arthropod barcoding and genotyping

Arthropods are the most diverse group of animals (Bánki et al. 2026), comprising many small species that are difficult to identify. This problem is exacerbated by a decline in the number of identification experts (Hopkins & Freckleton 2002). Hence, the need to expand the use of DNA barcoding to supplement conventional identification methods, cannot be denied. DNA-based methods used to date usually require tissue from the animals, which, given the small body size of arthropods, inevitably leads to the death of the individual. Here, we demonstrate that simple storage in a tube for 15 minutes suffices recover eDNA from virtually any arthropod species. This has the potential to revolutionize several areas of ecology and applied entomology, such as biodiversity monitoring and the design of bioassays.

First, our non-invasive method is highly valuable in biodiversity monitoring and conservation science. Our protocol allows rare or endangered species to be easily identified in the field, with no need to take them out of their natural habitat. This may also make the necessary research permits much easier to acquire. Similarly, in community science projects focused on environmental education, insects could be easily collected and identified. This is where the non-lethal eDNA method is of particularly great value, as “killing insects to teach environmental protection” does not exactly resonate with the general public. Moreover, our work holds great promise for the fast identification of wildlife confiscated from illegal trade, an increasingly frequent issue.

Aside from conservation implications, our work is also critical for applied entomology and behavioral science. Here, some approaches require identifying the taxonomic identity or genotype of a specimen, without harming it. This is important since even non-lethal invasive techniques of DNA sampling (e.g. removing a leg) are likely to bias its e.g. behavioral responses in bioassays (Milinski 1997). One concrete example is pesticide resistance management where cultures of resistant individuals need to be established from mixed populations, before being tested in bioassays. Our approach of non-invasive sampling allows researchers to genotype specimens before an experiment without killing or even influencing their behavior or physiology, and to link genotype and phenotype directly to one given individual.

### Technical considerations

The recovered eDNA traces in the tubes could derive from numerous sources, for example the insect’s feces, lost hairs and scales or saliva. Even a simple alcohol precipitation theoretically suffices to extract the eDNA of the insect. A clear advantage of this approach is its speed, simplicity and cost effectiveness. However, a DNA extraction using a dedicated cell lysis step significantly improved the DNA yield. Much of the left eDNA probably derives from actual cells and tissue, requiring a lysis to be released. It is thus worth investing the extra effort. We recommend adding glycogen as co-precipitant during DNA precipitation. The shed eDNA amounts are very low. The antler-like molecular structure of the glycogen molecule retains these small DNA amounts (Krehenwinkel; & Pekar 2015).

Interestingly, the addition of a paper strip to the tube to provide foothold to the insects, did not yield a significant increase in recovered DNA. In fact, the paper equipped tubes even worked slightly worse than empty ones. A possibility is that the smooth tube forces the insect to be more active when walking around in it. This may lead to more deposited eDNA.

We also tested the ideal duration of exposure in tubes. This should be a compromise between sufficient eDNA amount and time for the insect spend in the tube. We could detect all experimental specimens already after 7.30 minutes exposure. Only after 16 hours of exposure, the eDNA concentration increased considerably more. For practical reasons, an exposure between 7.30 – 15 minutes seems feasible and will ensure the sampled specimen remaining intact for release or further experimental steps.

All the various tested arthropod species were successfully identified, highlighting our approach as widely useable for research across the arthropod tree of life. The two Lepidoptera species *Chilo suppressalis* and *Plutella xylostella*, the Hemiptera species *Myzus persicae*, and the Coleoptera species *Phaedon cochleariae* performed particularly well. The high detectability of the two butterflies could be attributed to their wing scales, which possibly serve as an excellent source of eDNA. The high read count for *Myzus persicae* may stem from its natural secretion of honeydew, which will remain in large quantities in the tube (Lin et al. 2025). It is, however, unclear, why the beetle *Phaedon cochleariae* performed so well, as the species is mostly hairless.

It was also interesting that larvae of some species performed less well than their adult life stages. Larvae often have fewer structures such as hairs and scales. This is probably the best explanation for Lepidopterans, whose adults may leave eDNA in the form of wing scales. Differences in read abundances between species may also have been caused by primer template mismatches or GC bias in the template DNA (Shaffer et al. 2025; Piñol et al. 2015). Yet another simple explanation for the different performance of some species may be varying levels of mitochondrial copy numbers in their tissues (Wolany et al. 2026; Rath et al. 2024). A species with a higher mitochondrial copy number will also yield higher read numbers after PCR (Wolany et al. 2026; Krehenwinkel et al. 2017). This could also be relevant to explain different recovery for larvae and adults. However, the influence of life stage was strongly species-dependent. Large adult–larva differences occurred in two species, but no corresponding difference was detected in *P. cochleariae*. Consequently, the results do not support a universal adult–larva effect across all tested taxa (Friedrich et al. 2024).

Our simple non-invasive approach is ideally suited for DNA barcoding individual arthropod species. Specimens can simply be placed in tubes for a few minutes, recovering sufficient DNA for barcoding. But besides DNA barcoding, non-invasive sampling would be especially interesting for nuclear genetic analysis. Compared to the nuclear genome, mitochondria can show an up to 1000-fold increased copy number (DeHaan et al. 2004) and are thus much easier to amplify out of a mixed DNA sample than single copy nuclear genes. Recent work suggests that nuclear information can indeed be recovered from eDNA (Manel et al. 2025; De Vivo et al. 2026). In our experiment, the success rate varied widely for a nuclear microsatellite marker. The results, however, are encouraging and call for further optimization of the protocol. We only explored recovery of nuclear markers using gel electrophoresis. This may have missed some successful amplicons in very low concentrations. Sequencing the resulting PCR products may increase the successful recovery. An entirely non-invasive sampling of nuclear DNA would enable to study losses of genetic diversity, effects of hybridization, evolutionary adaptation, the presence of resistance mutations or phylogenetic relatedness.

## Acknowledgments

We thank Sabine Naber, and Petra Willems for help during laboratory work and sample processing. In addition, we thank Lina Frank for organizing the sequencing. This project was funded by the DFG (German Research Foundation) to H.K., project number 458109219.

## Author contribution statements

Arndt Schmidt, Judith Paetsch, Henrik Krehenwinkel, Christian Maus and Christian Baden conceived the ideas and designed methodology; Arndt Schmidt, Judith Paetsch, Marie Götz, Franziska Witt and Carolin Vollmer collected the data; Arndt Schmidt, Judith Paetsch, Henrik Krehenwinkel and Thomas Udelhoven analysed the data; Arndt Schmidt, Judith Paetsch, Henrik Krehenwinkel led the writing of the manuscript. All authors contributed critically to the drafts and gave final approval for publication.

## Data availability

The data that support the findings of this study are openly available in Dryad: http://datadryad.org/share/LINK_NOT_FOR_PUBLICATION/hSfPSzBGh-2AQvFIXhMVuEmb-D4I1mCUcnr5yn855rA

